# Retron-like reverse transcriptases in bacteriophages occur with tandem RNA arrays and diverse partner genes

**DOI:** 10.64898/2026.12.22.776200

**Authors:** Ilya J. Finkelstein, Yuzhen Ye

## Abstract

Some jumbo bacteriophages carry a reverse transcriptase (RT) gene next to a series of DNA repeats that resemble a CRISPR array. We examined 197 non-redundant phage loci and found evidence linking these systems to retrons, bacterial elements whose RT copies part of a structured RNA into DNA. A subset of these loci carries tandem arrays of RNA repeats whose predicted secondary structures resemble those of bacterial retron precursor RNAs. Reanalysis of published RNA-seq data from phage SA1 infecting *Mammaliicoccus lentus* showed that RNA from the phage’s five-repeat array is expressed alongside the RT and its downstream partner gene. Genes from at least seven protein families occur alongside the phage RTs. Some phages encode two distinct RTs, each sitting next to a separate copy of the same partner gene. These phage RTs phylogenetically group with viral and bacterial retron-class enzymes and are distinct from the prophage array-associated RT system UG27. Together, these findings identify a retron-related family of phage RTs. Sequence variation among the predicted RNA templates raises the possibility that a single enzyme produces several distinct DNA products from one array. These array-associated RTs could expand tools for multiplexed gene editing and intracellular DNA synthesis.

## Introduction

A recent computational screen of viral and metagenomic sequences reported a group of reverse transcriptase (RT) genes flanked by tandem DNA repeats, termed *array-associated reverse transcriptases* (ARTs), and noted a resemblance between those repeats and CRISPR arrays [1]. Independently, another group described a prophage array-associated RT system from unknown RT group 27 (UG27) [2]. Its RT and two accessory proteins copy tandem noncoding RNA (ncRNA) repeats into short, single-stranded DNAs. Whether jumbo-phage ARTs are related to CRISPR-associated RTs, to UG27, or to another family of prokaryotic retroelements remains unclear.

Although the tandem repeats resemble CRISPR arrays, individual repeat units encode structured RNA precursors similar to those of bacterial retrons. A retron RT copies part of a structured RNA into multicopy single-stranded DNA (msDNA), which remains attached to the RNA [3–6]. In characterized antiphage retrons, the RT and its RNA–DNA product regulate an effector protein that helps the bacterium defend against phage infection [7–11]. The precursor RNA (*msr/msd*) and its RT are typically encoded together in a cassette whose effector varies among retron families [7–9, 12, 13]. Even when precursor sequences differ, their ends pair to form an enclosing stem (a1/a2), and the 5^*′*^ *msr* region folds into characteristic stem-loops [14–16]. An unpaired guanosine in the *msr* region primes reverse transcription of the *msd* through its 2^*′*^-hydroxyl group, creating the characteristic 2^*′*^–5^*′*^ linkage between RNA and DNA [17, 18].

Here, we examined 197 non-redundant ART-RT-associated loci from phage genomes and metagenomes. A common arrangement consists of a tandem RNA array followed by an RT and a neighboring partner gene. Some loci encode a second, distinct RT with its own copy of the partner gene. We designate the two enzymes RT1 and RT2. The arrays we characterized encode 2–14 candidate *msr/msd* RNAs. Many RT1 enzymes retain the Region X and Y motifs characteristic of bacterial retron RTs. If the tandem repeats encode retron precursor RNAs, they should be transcribed during infection. We therefore reanalyzed published RNA sequencing data from phage SA1 [19]. The RNA array is abundantly expressed during infection, while junction-spanning reads support co-transcription of RT1 and its downstream partner gene. We identified at least seven families of neighboring phage proteins, six of which we designated homologous groups HG1–HG6. In 66 of 67 dual-RT records, each RT gene sits beside a copy of HG1 (one assembly is truncated at the second RT). RT2 lacks both retron motifs but retains the catalytic [YF]xDD signature in all full-length copies. Despite their differences, RT1 and RT2 group with viral and bacterial retron-class RTs outside typed bacterial retrons and are phylogenetically distinct from UG27 RTs. The predicted RNA structures, conservation of retron-specific RT motifs, and phylogenetic placement of the phage enzymes together support a retron-like function for phage ARTs. The tandem organization of their candidate RNA templates raises the possibility that a single phage RT can synthesize several distinct DNA products.

## Materials and Methods

### Phage genomes and metagenomic searches

Five cultivated jumbo phages (*Staphylococcus* phages vB_StaM_SA1, MarsHill, LY01, and S6; *Listeria* phage LPJP1) and soil metagenomic contig L0050 reported by Yoon et al. served as initial seeds [1, 20]. Each seed genome was screened individually for canonical CRISPR arrays at default settings with MinCED v0.4.2 [21, 22] and PILER-CR v1.06 [23], alongside *Aquifex aeolicus* VF5 (NC_000918.1) as a positive control (six and five arrays detected, respectively). To identify additional cultivated phages, 36,002 quality-filtered phage genomes from INPHARED (including 831 jumbo phages ≥ 200 kb) were annotated with Prodigal-gv v2.11.0 and searched with HMMER v3.4 against the 45-profile myRT collection and with Infernal v1.1.5 (*E* ≤ 10^*−*3^) using five seed RNA covariance models (SA1, MarsHill, LY01, S6, and LPJP1; zero false positives across 22,612 random non-RT flanking windows and 1,182 phage orphan-RT windows) [24–29].

To survey uncultivated viral diversity, we iteratively searched compiled public viral databases (EMBL VIRE v3, JGI IMG/VR v4, the Huge Phage Genome Collection, SPIRE v1, and ENA assemblies) and assembled metagenomic contigs from AWS Open Data Logan / INSDC SRA with profile HMMs [20, 30–35]. Fourteen custom round-3 HMMs were constructed: canonical ART RT1 C-terminal thumb (`ART_CTERM`), N-terminal domain (`ART_NTERM`), and full-length RT1 (`ART_FL`, which also cross-detects boundary environmental viral retron RTs), RT2 (`ART_RT2`), environmental viral retron RT (`ENVRETRON_FL`), bacterial clade 11 reference profiles (`clade11-A/B`), six recurring flanking homologous groups (HG1–HG6), and the viral non-virion RNA polymerase subunit nvRNAP. Empirical bit-score cutoffs for the RT1 and flanking-family profiles were calibrated against reversed-sequence and column-permuted decoys so that zero decoy hits passed threshold, whereas the RT2 discovery cutoff was set manually to 120.0 bits (above the 58.0-bit decoy maximum and 38.0-bit canonical-retron maximum). Logan SRA assemblies were queried via a two-stage flanking-family bait screen followed by generic retron-RT filtering (myRT `RVT-Retrons` or Toro general retron RT above 50 bits with an intact [YF]xDD palm).

Deduplicating identical accession records within each catalog and removing two non-ART RTs (one matching myRT RVT-UG2 [28] and one matching a bacterial type II-A3 retron cutoff [13]) yielded 226 ART-RT database records: 12 GenBank jumbo phages [24, 36], 170 viral-database records [30, 31, 33–35], L0050 [1, 20], and 43 Logan SRA contigs [20] (**Table S1**; Supplementary Data S1). These correspond to 213 byte-unique 24-kb window sequences and 197 non-redundant windows (Supplementary Data S1). Each locus was extracted as an RT-sense ± 12-kb window (wrapping circular replicons) and translated under Genetic Code 11, except IMGVR_UViG_3300051784_000042 (Genetic Code 4, verified with pyrodigal-gv v0.3.2 [37]). Annotated sequences of the 197 non-redundant windows are provided in Supplementary Data S2. Across the 294 RT ORFs (264 unique proteins: 263 [YF]xDD-retaining RTs—257 full-length and six contig-edge-partial or N-terminally frameshifted/truncated—plus one 211-aa 3^*′*^-truncated RT2 fragment), all 264 unique RT proteins were clustered by single-linkage global Needleman–Wunsch alignment (≥ 80% length ratio) at 95% (NR95, 81 clusters) and 85% (NR85, 61 clusters) amino-acid identity. Loci were assigned to gene arrangements by RT clade and calibrated flanking-profile calls (pyhmmer v0.11.1 [38]) in the precedence order dual-RT, nvRNAP-linked, compact (HG3 or HG4), RT2-only (RT2 with HG1), staphylococcal (HG5 or HG6), and HG1-linked, leaving single-RT1 loci without a typed partner unassigned. Because the 120-bit RT2 discovery cutoff falls within the score range of RT2-only enzymes, 65 viral-database contigs carrying an RT2-only cassette at 102.0–118.8 bits were excluded from the 226-record census, whereas 21 Logan SRA RT2-only loci admitted through the flanking-bait screen and assigned phylogenetically were retained (**Table S1**).

### RT motifs, structure prediction, and structural homology search

All 4,208 unique proteins across the 226 locus windows (5,551 ORFs) were searched against Pfam-A v38.2 with HMMER v3.4 [27]. To quantify whole-contig RT associations for HG1–HG6 and nvRNAP across the compiled viral databases, we rescored six-frame stop-to-stop ORFs (≥ 60 codons) on contigs lacking an above-cutoff RT against the ART RT1 and RT2 profiles without a bit-score threshold; contigs were classified as sub-cutoff RT2-linked (38.0–120 bits within eight ORFs) or RT-free (*<* 25 bits across the contig and ≥ 2.5 kb from contig ends).

Six representative ART-RT monomers were folded with AlphaFold 3 on the AlphaFold Server (model AlphaFold-beta-20231127; five samples per job, templates enabled; top-ranked model analyzed and residues with pLDDT *<* 70 treated as low-confidence) [39]. Models were superposed onto cryo-EM structures of RT-Eco4 (PDB 9E8Z, chain H; thumb residues 239–309) and RT-Eco1 (PDB 7V9U, chain A), and onto group II intron RT GsI-IIC (PDB 6AR1, chain A; thumb/DBD residues 297–418) as a non-retron baseline, with TM-align (tmtools v0.3.0; normalized by the shorter chain unless noted for isolated 71-residue RT-Eco4 thumb comparisons) and rendered with DSSP secondary-structure assignments in UCSF ChimeraX v1.12 [17, 40–44].

For database-wide structural homology searches, we encoded 582 unique proteins and their decoys into 3Di sequences with ProstT5 and searched AFDB50 (v6, release 2025_03; 66.7 million entries) using Foldseek [45–47]. The 1,746 queries comprised 316 flanking-family proteins and 266 pre-exclusion candidate RTs (the 264 census RTs and two excluded RTs as positive controls), each paired with a reversed and a residue-shuffled decoy. Hits sharing ≥ 80% sequence identity with the query were excluded, and the reporting threshold was set conservatively to 350 bits on a 25-bit step grid above the highest decoy score (330 bits from a residue-shuffled RT; 51/177 HG1 queries passed 350 bits and 83/177 exceeded 330 bits; 265/266 candidate RTs and 263/263 [YF]xDD-retaining census RTs passed 350 bits). AlphaFold 3 models of the six representative RTs and the isolated SA1 RT1 N-terminal domain (residues 1–209, sliced from the full-length SA1 RT1 model) were also searched against pdb100 on the Foldseek Server.

### ncRNA discovery and covariance modeling

In the seed genomes, we identified candidate retron ncRNAs in RT-centered ± 12-kb windows using a motif-and-stem scanner requiring complementary Watson–Crick a2/a1 arms (≥ 8 bp, ≤ 1 mismatch; ≥ 11 bp in tandem runs of ≥ 3 units separated by ≤ 300 nt with ≤ 15-nt adjacent unit overlap) and total length 100–300 nt [6, 14–16, 48]. We predicted secondary structures with RNAfold v2.7.2 and RNAstructure v6.6 and drew each figure panel at a uniform nucleotide scale, selecting the scanner monomer with the longest a2/a1 arms for SA1 and L0050 (on SA1 monomer 4, candidate *msr* nt 1–70 and *msd* nt 85–184 flank a short intervening hairpin at nt 71–84) and the highest-scoring covariance-model hit for LPJP1 and Dual-RT [49, 50]. The five SA1 monomers were aligned with MAFFT (L-INS-i) to compute per-column sum-of-pairs nucleotide identity along monomer 4 [51]. Reference bacterial retron structures used PDB 9I2F for Retron-Eco2 and sequenced RT-DNA boundaries from Khan et al. for Retron-Eco4 and Retron-Eco1 [14, 18].

To build five expanded Infernal v1.1.5 covariance models (Dual-RT *msr/msd*, Dual-RT intergenic region [IGR], Compact-RT1 ncRNA, L0050-like repeat, and RT2-only IGR), we dereplicated intergenic sequences by shared 8-mer overlap (*<* 0.92 of unique 8-mers), aligned them with MAFFT (L-INS-i), folded consensus structures with RNAalifold v2.7.2 (RIBOSUM scoring), and built and calibrated each model [29, 49, 51]. All RT-sense windows were scanned with Rfam v15.0 (gathering cutoffs) [52] and with 11 custom covariance models (the five seed models, a pooled seed model combining their 24 repeats, and the five expanded models), retaining non-overlapping hits (≤ 20% overlap of the shorter hit) at *E* ≤ 10^*−*3^ (default per-window search space; rescaling to a fixed 1-Mb search space retains 548 of 554 hits and 2–5 Dual-RT *msr/msd* hits in all 67 dual-RT records). Base-pair covariation and statistical alignment power were tested on the dereplicated alignments with R-scape (*E* ≤ 0.05, two-set test) [53].

### Stranded RNA-seq analysis of phage SA1 infection

We reanalyzed paired-end RNA-seq libraries from phage vB_StaM_SA1 infecting *Mammaliicoccus* (formerly *Staphylococcus*) *lentus* JTB1-3 across three biological replicates sampled before infection and at 5, 15, and 55 min post-infection (SRA PRJNA836150, SRR19152324–SRR19152335) [19]. Reads were adapter-trimmed with fastp v0.23.4 (`--disable_quality_filtering --disable_trim_poly_g -L`) and mapped in end-to-end very-sensitive mode (default 500-nt maximum insert) with Bowtie2 v2.5.2 against a combined reference of phage SA1 (MW218148.1) and the *M. lentus* H29 chromosome and plasmids (CP059679.1–CP059681.1), used as a competitive host reference because no JTB1-3 genome assembly is publicly available [54, 55]. Primary phage alignments with MAPQ ≥ 10 (SAMtools v1.19.2; ≥ 98.4% of array-mapped reads map uniquely) were used to generate the locus coverage tracks [56]. Because Read 2 aligned in the sense orientation for 99.64% of phage coding-sequence reads, consistent with a dUTP stranded protocol, plus-strand sense coverage was taken from forward-strand Read 2 alignments. Junction-spanning read pairs were counted from a quality-trimmed (`-q 20 -l 25`) concordant proper-pair realignment (`--no-mixed --no-discordant -X 1000`) up to a 1,000-nt maximum insert and cross-checked against the default 500-nt first-pass alignments. Rho-independent terminators were predicted at default settings with TransTermHP v2.08 [57].

### Phylogenetic and co-divergence analyses

Two outgroup-calibrated RT datasets were assembled. The 1,089-RT superfamily dataset combined 69 [YF]xDD-retaining ART-RT representatives clustered at 90% identity (62 RT1 and 7 RT2, retaining named-phage and arrangement exemplars) with 1,020 reference RT records: 334 bacterial reference retrons across 12 types plus clade 2 and clade 11, 89 environmental viral retron-class RTs (IMG/VR UViGs, one per vOTU, ≥ 250 aa, ecosystem- and length-matched to UG27 after removing one overlap with ART_026), 13 experimentally validated bacterial retrons, 12 non-retron controls (including the LPJP1 group II intron RT), 104 viral UG27 RTs, and 468 RefSeq bacterial RTs sampled across 44 of the 45 myRT classes (20 of which belong to myRT RVT-Retrons) [2, 7, 13, 28]. These 1,020 reference records represent 1,001 unique protein sequences; the 19 duplicates comprise 13 uncultivated-viral records duplicated within UG27 or the environmental viral retron-RT set, three NCBI accessions shared across RefSeq assemblies within non-retron classes, and three retrons shared between the Mestre NCBI and validated UniProt sets. The 195-RT focused dataset combined 84 ART-RT representatives (95% identity; 71 RT1, 13 RT2) with 66 Mestre reference retrons, 13 validated retrons, 20 environmental viral retron-class RTs, and 12 non-retron outgroups [7]. Sequences were aligned with MAFFT (L-INS-i), trimmed to columns with ≥ 20% non-gap characters (484 and 494 columns), and used to infer unrooted maximum-likelihood trees in IQ-TREE v3.1.4 under ModelFinder best-fit models with 1,000 UFBoot and 1,000 SH-aLRT replicates [51, 58–60]. Sensitivity controls on the focused set used site-heterogeneous PMSF models, realignment of the remaining 182 sequences after removing RT2, and the 200 match states of Pfam RVT_1 alone [61]. All tips were scored with HMMER v3.4 (*E* ≤ 10) against the general (160-bit cutoff) and 29 type- and clade-specific retron HMMs of Toro and the 45 myRT class profiles [13, 28].

Within-ART phylogenies were inferred with MAFFT (L-INS-i) and IQ-TREE v3.1.4 across the 265 unique [YF]xDD-retaining pre-exclusion candidate RTs and pruned to the 263 census ART-RTs (1,000 UFBoot replicates; **Fig. S2A**), and for unique discovery-scan proteins of each flanking family (HG1 tree in **Fig. S2B**). Mirror-tree co-divergence was tested by pairing each flanking protein with its nearest same-strand [YF]xDD-retaining RT, collapsing identical tip pairs, and evaluating Pearson *r* (*R*^2^) and Spearman *ρ* between pairwise patristic-distance matrices with one-sided 5,000-permutation Mantel tests (minimum *p* = 0.0002; verified with 100,000 permutations for HG1–RT1, 0 as extreme, *p <* 10^*−*5^), analyzing RT1- and RT2-paired subsets separately. To control for vertical co-inheritance on shared phage genomes, we compared flanking-family correlations against 66 single-copy neighboring phage control families (≥ 8 shared loci, clustered across window proteins at *E* ≤ 10^*−*5^ and ≥ 60% bidirectional coverage) and against cross-paralog correlations across the 63 viral-database dual-RT loci encoding one HG1a and one HG1b.

## Results

### Array-associated RNAs resemble retron msr/msd structures

We first examined the noncoding region upstream of the RT1 gene in *Staphylococcus* jumbo phage SA1 and identified an array of five tandem RNA repeats (**Fig. 1A**). Each repeat, hereafter termed a monomer, contains a candidate *msr* region and a candidate *msd* region (**Fig. 1C**). Neither MinCED nor PILER-CR called a CRISPR array at default settings in SA1 or in any of the other five initial seed genomes. In the MaxExpect secondary structure of representative monomer 4 (**Fig. 1D**), 16-nt 5^*′*^ and 3^*′*^ ends complementary at 15 of 16 positions form a 12-bp closing stem. This stem encloses a central junction with an unpaired candidate priming guanosine (G17, hereafter G*), two short 5^*′*^ stem-loops (SL1 and SL2), and a long 3^*′*^ hairpin. Folded individually, four of the five SA1 monomers form the closing stem under minimum-free-energy (MFE) folding, and three leave G* unpaired (two of five under MaxExpect, including monomer 4). Across the five repeats, mean pairwise nucleotide identity was higher in the 5^*′*^ region than in the 3^*′*^ hairpin region (**Fig. 1B,C**). The strongest conservation was in SL2, where mean identity reached 0.83 and 13 of 14 core positions were identical across all five units (AUAUGAAUACGUAU in monomer 4, nt 46–59; position 51 varies). These conserved stem-loops explain the superficial resemblance to CRISPR arrays, while the intervening sequences are predicted to fold into variable hairpins. This architecture resembles a bacterial retron precursor ncRNA, so we adopt retron nomenclature for the candidate features: the 5^*′*^ (a2) and 3^*′*^ (a1) closing stem, the unpaired guanosine at the canonical priming position, the conserved *msr* region, and the variable *msd* hairpin (**Fig. 1C,D**).

**Figure 1:**
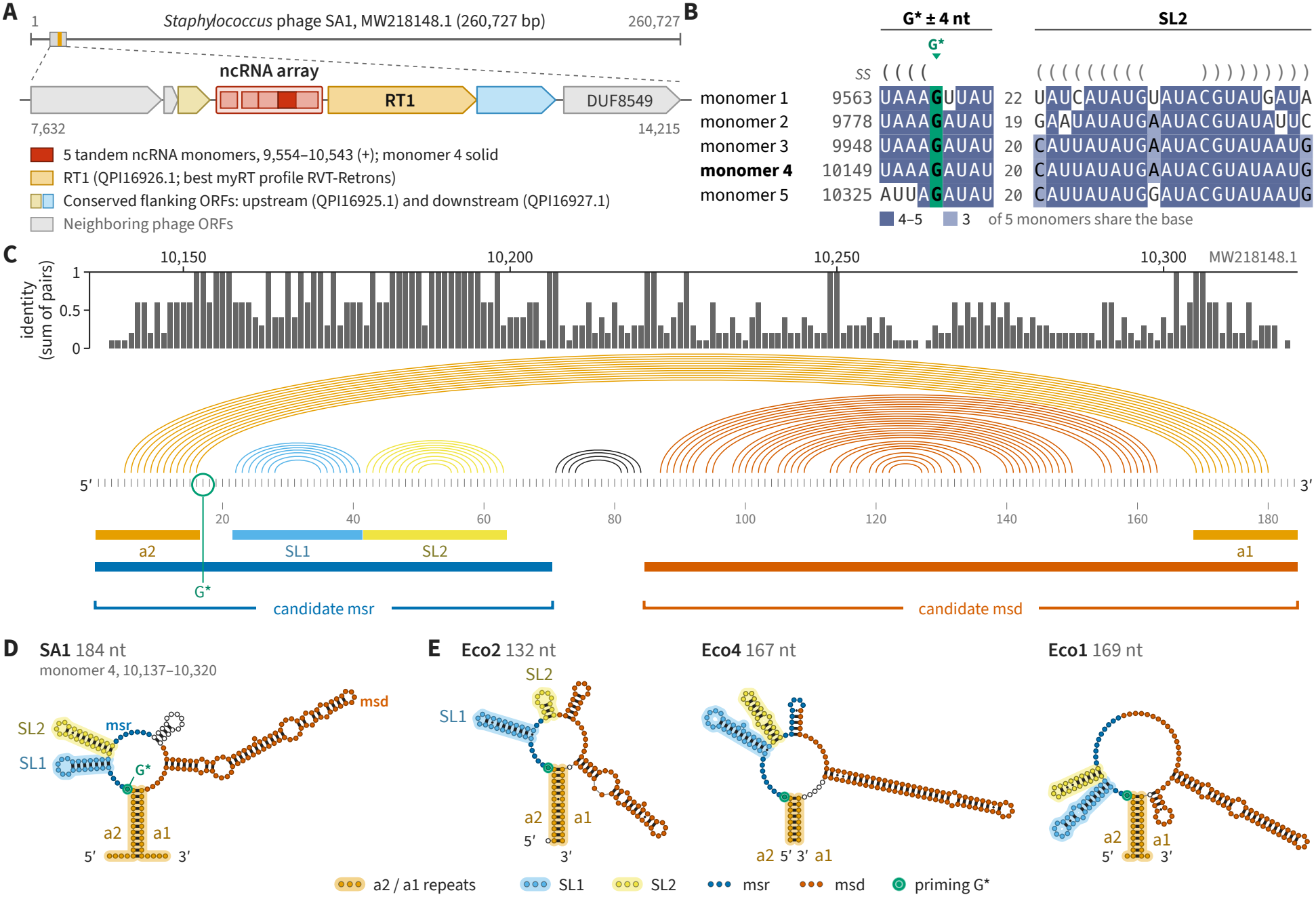
The SA1 repeat array and its predicted RNA secondary structures. **(A)** Genome map and ART locus of *Staphylococcus* jumbo phage vB_StaM_SA1 (GenBank MW218148.1), drawn to scale. **(B)** Alignment of the five monomers around the candidate priming guanosine (G* ± 4 nt) and stem-loop SL2; numbers give the first nucleotide shown and the nucleotides omitted between windows. **(C)** Per-column sum-of-pairs nucleotide identity across the five monomers along monomer 4, shown above its predicted base-pair arcs and candidate *msr* (nt 1–70) and *msd* (nt 85–184) regions flanking a short intervening hairpin (nt 71–84). **(D)** MaxExpect predicted secondary structure of monomer 4. **(E)** Bacterial retron ncRNAs Retron-Eco2 (branching guanosine G15 from cryo-EM PDB 9I2F), Retron-Eco4, and Retron-Eco1, folded uniformly with MaxExpect at the same nucleotide scale, with *msd* defined from sequenced RT-DNA [14, 18].

The predicted fold of representative SA1 monomer 4 (**Fig. 1D**) resembles MaxExpect secondary structures predicted at the same nucleotide scale for bacterial retron ncRNAs (**Fig. 1E**). These include the 132-nt RNA sequence from the Retron-Eco2 cryo-EM structure, in which the corresponding guanosine (G15) forms the 2^*′*^–5^*′*^ branch linking the RNA to msDNA (PDB 9I2F) [18], as well as Retron-Eco4 (167 nt) and Retron-Eco1 (169 nt) [14].

The RTs abutting these RNA arrays also resemble bacterial retron enzymes. Of the 45 profiles in the myRT (RVT-All) collection, the retron profile (RVT-Retrons) gave the highest score for every array-associated RT in the initial phage set [28]. NCBI likewise annotates the array-adjacent RTs of *Staphylococcus* phages LY01 (WRM43423.1) and PALS_2 (QDJ97640.1) as *“retron-type RNA-directed DNA polymerase”*.

### Transcription of the SA1 array and its neighboring genes reveals a co-transcribed two-gene system

To determine how this neighborhood is transcribed during infection, we reanalyzed paired-end RNA-seq data from phage SA1 infecting *M. lentus* [19]. Coverage across the locus is consistent with three main transcripts (**Fig. 2**). The first spans a conserved upstream ORF (HG6; 9,124–9,447) that precedes the array in all 11 complete staphylococcal jumbo phages that we identified. Coverage of this upstream ORF dropped sharply near a predicted terminator hairpin (9,457–9,484, confidence score 95) in the 106-bp spacer before the array (9,448–9,553). In all nine infected libraries, sense-strand coverage fell to zero across 30 consecutive nucleotides (9,466–9,495) overlapping the predicted terminator hairpin. Although standard RNA-seq does not map transcription start sites directly, this gap and the late rise in HG6 expression suggest that HG6 and the ncRNA array are expressed independently. Transcript 2 spans the five-monomer ncRNA array (9,554–10,543). This RNA is already abundant at 5 min and peaks at 15 min, when it accounts for 6.7–8.3% of phage sense reads. Mean per-base sense coverage across the array exceeded that of RT1 by 8.3-fold at 5 min, 29.1-fold at 15 min, and 31.6-fold at 55 min. Depth was uneven across the five repeats, rising more than 400-fold from the 5^*′*^ edge of monomer 1 to monomer 3 before dropping sharply within monomer 4 (position 10,213); at 15 min, individual monomers spanned 0.9- to 55-fold RT1 coverage.

**Figure 2:**
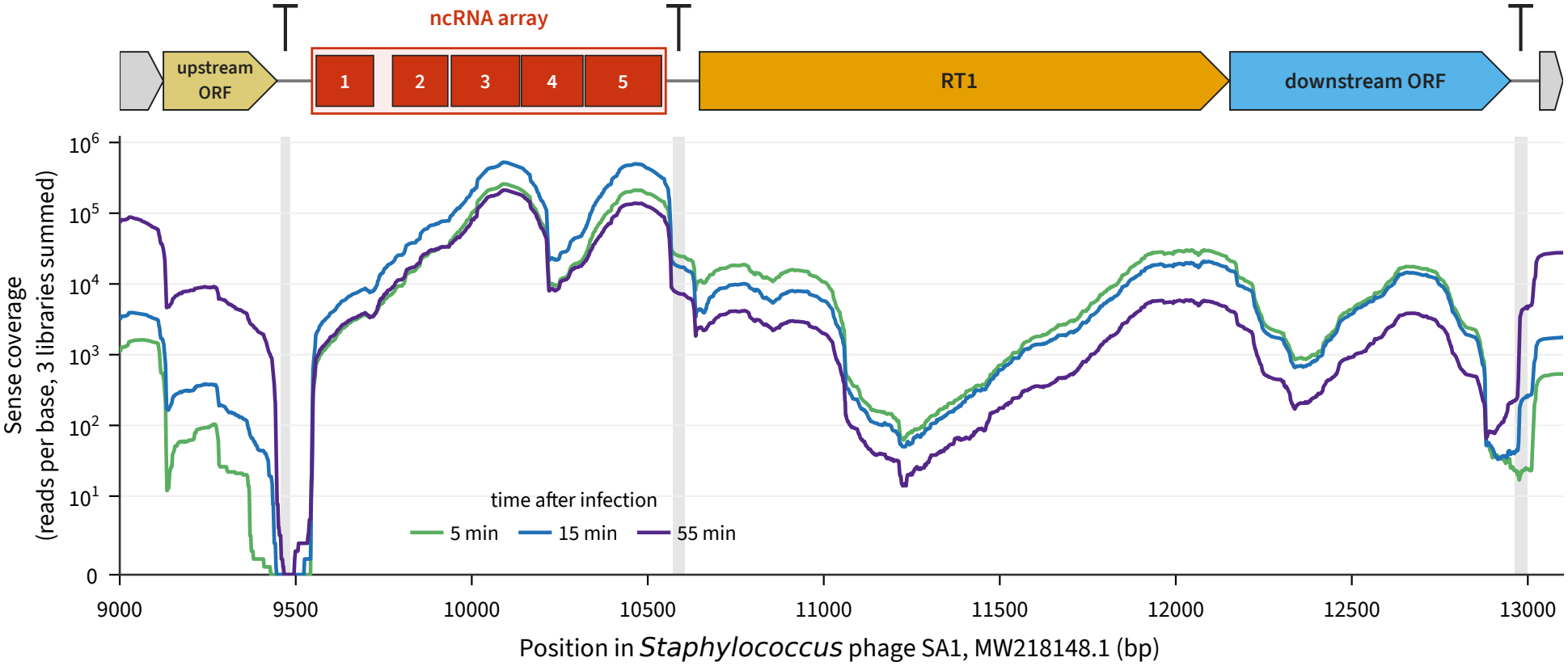
Transcription across the SA1 locus during infection. Top: locus map drawn to scale; T glyphs and vertical gray bands mark high-confidence predicted intrinsic terminators (TransTermHP confidence ≥ 90). Bottom: unnormalized plus-strand sense RNA-seq depth summed across three biological replicates at 5, 15, and 55 min after infection.

Across all 11 complete staphylococcal phages, a predicted intrinsic terminator lies upstream of RT1 (immediately 3^*′*^ of the scanner-mapped array in all four seed phages; 10,571–10,605 in SA1). In SA1, sense-strand coverage dropped 6.6-fold at position 10,565, six nucleotides upstream of the predicted terminator hairpin. Coverage nevertheless extended past the terminator into RT1 (10,647–12,152) and across the junction with the conserved downstream ORF (HG5; 12,154–12,951) (**Fig. 2**). At all three time points, concordant read pairs bridged the array–RT1 interval (11,629 pairs total, or 0.26–1.26% of array-internal pairs), indicating that a small fraction of array transcripts extended past the predicted terminator. After normalizing for total phage-mapped reads, coverage of both RT1 and HG5 was highest at 5 min and fell by 55 min (**Fig. 2**). None of the 11 staphylococcal phages had a predicted intrinsic terminator between RT1 and HG5. Together, these observations support co-transcription of RT1 and HG5 as a third unit, similar to bacterial retron toxin–antitoxin operons.

### Gene families and RNA arrays across 226 ART-RT records

Of the 226 ART database records identified in phage genomes and metagenomes, 203 organized into six recurring gene arrangements involving seven flanking protein families (**Fig. 3A**; **Table S1**). These families comprise six homologous groups (HG1–HG6) and a viral non-virion RNA polymerase subunit (nvRNAP). The remaining 23 records (21 non-redundant windows) carried RT1 without a detectable member of any of the seven families (**Table S1**; Supplementary Data S1).

**Figure 3:**
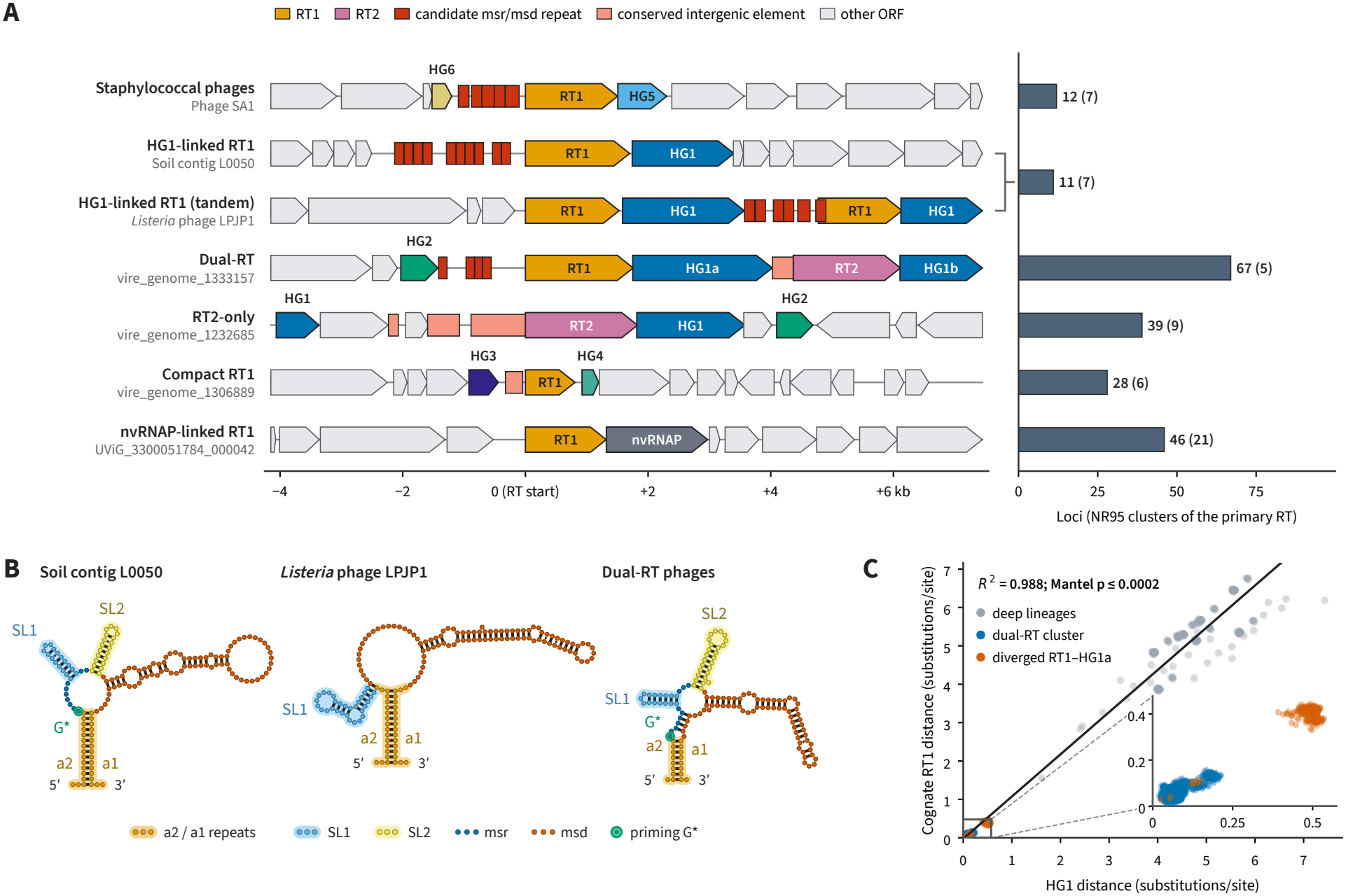
Survey of 226 phage and metagenomic ART-RT records. **(A)** Left: representative loci for the six arrangements drawn to scale in RT sense around the first RT start codon (both single-copy L0050 and tandem *Listeria* phage LPJP1 are shown for HG1-linked RT1); HG6 and HG5 are the conserved upstream and downstream ORFs of SA1 (**Fig. 1A; Fig. 2**). Red and salmon boxes show predicted noncoding RNA elements. Right: database records per arrangement (primary-RT NR95 clusters in parentheses; non-redundant window counts in **Table S1**; annotated window sequences in Supplementary Data S2); 23 single-RT1 records without a typed flanking gene (21 NR95 clusters) are omitted. **(B)** Predicted secondary structures for representative repeat monomers from L0050 (158 nt; G17 at G*), *Listeria* phage LPJP1 (165 nt; G19 paired at the base of SL1, unmarked), and dual-RT phage vire_genome_1333157 (138 nt; G10 at G*). **(C)** Pairwise patristic distances between HG1 proteins and their cognate RT1 proteins across 74 unique HG1–RT1 protein pairs (2,701 comparisons). Inset: the 2,145 comparisons across all 66 unique RT1–HG1a pairs of the dual-RT cluster (*R*^2^ = 0.971; 63 of these loci also carry a single intact RT2–HG1b pair), separating the 61-pair core (*R*^2^ = 0.59) from comparisons involving the five-phage diverged RT1–HG1a group (trees in **Fig. S2**).

Three of the six arrangements center on HG1, the most widespread partner family (**Fig. 3A**; record and cluster counts in **Table S1**). The simplest links RT1 to a downstream HG1 gene, usually as a single RT1–HG1 pair (as in soil contig L0050) and once as a tandem pair in *Listeria* phage LPJP1. Dual-RT cassettes combine two distinct reverse transcriptases in one locus, placing HG1a downstream of RT1 and a separate copy, HG1b, downstream of RT2. In RT2-only loci, RT1 is absent and HG1 copies flank RT2.

The remaining three arrangements lack HG1 (**Fig. 3A**; **Table S1**). Staphylococcal phage loci place the RNA array and RT1 between HG6 upstream and HG5 downstream, compact-RT1 loci place RT1 between HG3 and HG4, and nvRNAP-linked loci usually place the nvRNAP subunit gene immediately downstream of RT1. Together, these six layouts show that related phage RTs associate with distinct partner families (**Table S1**).

Upstream of RT1, L0050 carries 14 tandem scanner repeats (10 covariance-model hits at *E* ≤ 10^*−*3^), LPJP1 carries six covariance-model hits before its second RT1–HG1 pair, and dual-RT loci carry two to five covariance-model hits. In all three arrays, the ends of a representative repeat are predicted to form a closing stem that encloses a variable candidate *msd* hairpin (**Fig. 3B**). The candidate priming guanosine is unpaired in L0050 and the dual-RT example. In LPJP1, the corresponding guanosine pairs at the base of the first stem-loop. Compact RT1 loci carry a single predicted RNA that lacks the enclosing stem of the tandem repeats. We detected no upstream ncRNA in any of the 46 nvRNAP-linked records (**Fig. 3A**).

In all 67 dual-RT records, a single conserved 339–346-nt sequence fills the interval between HG1a and RT2 (**Fig. 3A**). Unlike the candidate *msr/msd* repeats upstream of RT1, its predicted consensus fold forms two separate stem-loop domains without an enclosing a2/a1 stem, and a conserved Shine–Dalgarno sequence immediately precedes the RT2 start codon (**Fig. S1**). RT2-only loci likewise lack arrays of candidate *msr/msd* RNAs and carry distinct conserved intergenic elements upstream of RT2 (**Fig. 3A**). Among the five expanded RNA alignments, R-scape detected statistically significant covarying base pairs only in the Compact-RT1 ncRNA and RT2-only intergenic-region (IGR) alignments (two in-structure pairs each). The dual-RT HG1a–RT2 sequence diverges too little to test covariation (**Fig. S1**), so whether it is an RT2 template, a cis-regulatory leader, or an RNA processing site remains unclear.

Across the broader survey of viral contigs, six of the seven partner families occurred predominantly with an RT, whereas HG4 was more often found on contigs without a detectable RT. Among the six unannotated groups (HG1–HG6), only HG1 yielded structural matches above the empirical 350-bit threshold: parts of 51 of 177 unique HG1 proteins aligned to automated GNAT-family N-acetyltransferase entries in AFDB50, consistent with the prediction that HG1 contains GNAT folds [1].

To test whether partner genes co-diverged with their RTs, we compared pairwise patristic distances between each flanking family and its adjacent RT (mirror-tree analysis; **Fig. 3C**), using 66 single-copy neighboring phage gene families as a baseline for vertical co-inheritance. Across all 74 unique HG1–RT1 pairs, comparisons between deeply separated lineages accounted for much of the strong HG1–RT1 correlation (**Fig. 3C**; **Fig. S2**). Among the 66 unique RT1–HG1a pairs of the dual-RT cluster, 63 come from viral-database dual-RT loci carrying a single intact HG1a and HG1b. Across these 63 loci, cognate pairs correlated much more strongly than cross-paralog or paralog pairs (*r* = 0.99 for HG1a–RT1 and 0.81 for HG1b–RT2, versus *r* = 0.26–0.32; within the 58-locus core, *r* = 0.77 for HG1a–RT1 versus 0.68 for HG1b–RT1). Five of the 63 phages diverged from the remaining 58-locus core seven- to eightfold more than core members diverged from one another in both RT1 (median 0.41 substitutions/site) and HG1a (0.49, versus 0.05–0.06 within the core). By contrast, RT2 and HG1b in those same five phages remained close to the core group (**Fig. 3C**, inset; **Fig. S2**). Neighboring single-copy genes across the dual-RT cluster also did not track RT1 divergence (median *r* = 0.01 across 11 families). Because those five phages form a single clade in HG1a (UFBoot = 98%) but not in RT2, HG1b, or neighboring genes, this pattern is consistent with horizontal replacement of the RT1–HG1a module.

### Domain architecture and predicted structures of RT1 and RT2

To determine which retron RT features phage RT1 and RT2 conserve, we compared them with bacterial retron RTs and a group II intron RT from *Listeria* phage LPJP1. Sequence alignments anchored at the catalytic aspartate dyad in motif 5 ([YF]xDD) and AlphaFold 3 models of six phage RTs show that RT1 enzymes have a retron-type Fingers–Palm–Thumb architecture, in most lineages preceded by an N-terminal extension of 90–245 aa (**Fig. 4A–C**) [39]. In the bacterial retron enzymes RT-Eco4 and RT-Eco1, as in minimal compact RT1 (269 aa), a short N-terminal leader (10–52 aa) precedes the fingers (motifs 1–2), Region X, the palm (motifs 3–7), and a three-helix thumb [12, 17, 41]. By contrast, the N-terminal extensions of the other phage RTs span 153 aa in nvRNAP-linked RT1, 209 aa in SA1 RT1, 245 aa in dual-RT RT1, 90 aa in divergent RT1 (a seven-member group lacking Regions X and Y), and 240 aa in dual-RT RT2 (**Fig. 4A**).

**Figure 4:**
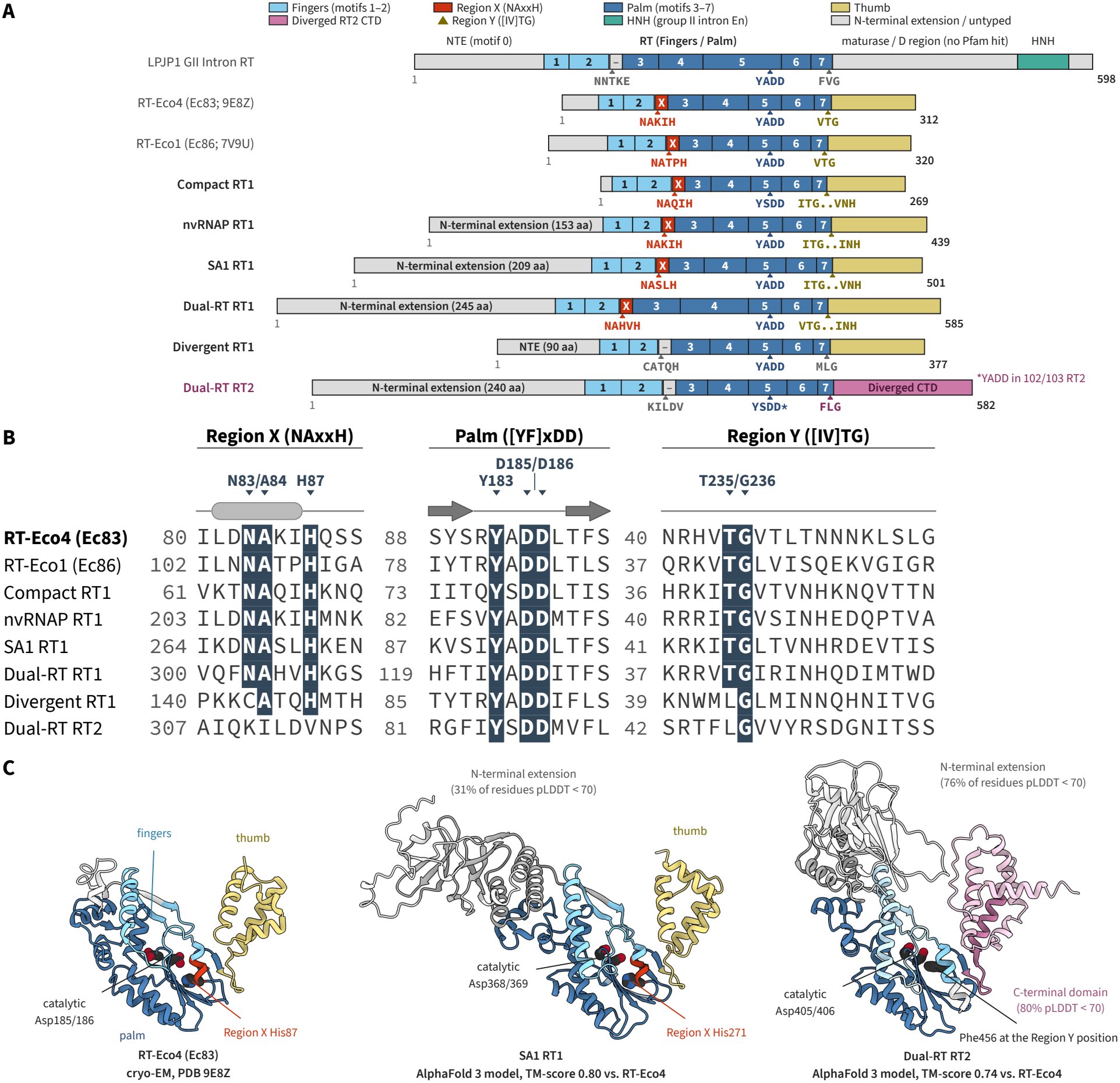
Sequence motifs and predicted structures of phage RT1 and RT2. **(A)** Domain architectures drawn to scale and aligned on the catalytic aspartate dyad in motif 5 ([YF]xDD). **(B)** Ungapped motif windows for Region X, palm motif 5, and motif 7/Region Y across the eight bacterial retron and phage ART representatives in (A) (excluding the group II intron RT). Dark cells show motif residues identical to RT-Eco4 (numbered at top beneath its secondary structure: cylinder, helix; arrows, *β*-strands). **(C)** Cryo-EM structure of RT-Eco4 (PDB 9E8Z) and full-length AlphaFold 3 models of SA1 RT1 and Dual-RT RT2 in the same orientation and scale, colored as in (A). Sticks show the catalytic aspartate dyad, the Region X histidine (absent in RT2), and RT2 Phe456 at the Region Y position; pale ribbon shows low-confidence regions (pLDDT *<* 70).

Of the 264 unique ART-RT proteins, 263 (257 full-length and six contig-edge-partial or N-terminally frameshifted/truncated ORFs) retain both catalytic aspartates of the [YF]xDD motif in the motif-5 *β*-hairpin (**Fig. 4B**); the sole exception is a 211-aa 3^*′*^-truncated RT2 fragment lacking the palm dyad. Both RT1 and RT2 therefore keep an intact polymerase active-site signature. The two groups diverge at Region X (NAxxH) and Region Y ([IV]TG and adjacent [IV]NH), the retron-specific motifs implicated in *msr* recognition and 2^*′*^–5^*′*^ branched DNA priming [12, 17]. Most RT1 proteins retain NAxxH (144/160, 90%; none of the remaining 16 carries NAxxH elsewhere in the protein) and [IV]TG (146/160, 91%; 149/160, 93% carrying [IV]TG or [IV]NH), consistent with the mechanism of priming in bacterial retrons. By contrast, all 103 RT2 enzymes (spanning dual-RT RT2 and RT2-only sublineages) lack both motifs and instead carry [FVI]LG in motif 7; 63% (65/103) carry FLG, which occurs in 27% (121/448) of sampled RefSeq non-retron RTs and all 104 UG27 RTs, but is absent from bacterial retrons (0/367) [7]. Since RT2 lacks both retron motifs yet retains the catalytic dyad, we propose that it acts on a different template or initiates synthesis without canonical 2^*′*^-OH branching.

The AlphaFold 3 models place RT1 in the retron fold (**Fig. 4C**). Across their RT and C-terminal domains, all five RT1 models superimpose more closely onto cryo-EM RT-Eco4 (TM = 0.72–0.86, RMSD = 2.00–3.41 Å; TM = 0.66–0.78 vs. RT-Eco1) than onto a group II intron RT comparator (PDB 6AR1, TM = 0.61–0.76). Their isolated C-terminal domains likewise match the 71-residue RT-Eco4 thumb (TM = 0.62–0.77, normalized by the reference thumb) rather than the group II intron thumb/DBD (residues 297–418, TM = 0.35–0.39). Even divergent RT1, which lacks canonical NAxxH and [IV]TG (0/7) but retains the Region X histidine in all seven proteins (H147 in CATQH in the modeled exemplar), folds its C-terminal domain into a retron-type thumb (TM = 0.77, RMSD = 2.07 Å vs. RT-Eco4 residues 239–309). In full-length SA1 RT1 (pTM = 0.80), 144 of the 209 N-terminal extension residues are predicted at pLDDT ≥ 70 (peak 92.2) as a compact domain. Dual-RT RT2 conserves the Fingers–Palm fold (TM = 0.74 and RMSD = 2.97 Å vs. RT-Eco4 across the RT and C-terminal domains, compared with 0.64 vs. 6AR1; TM = 0.82 for the RT domain alone). The model does not resolve whether the 122-aa RT2 CTD adopts a thumb fold: 80% of its residues have pLDDT *<* 70 (**Fig. 4C**). Across its N-terminal 83 residues (25 at pLDDT ≥ 70), 69 align to the 71-residue RT-Eco4 thumb at TM = 0.64.

Foldseek searches of the six AlphaFold 3 monomer models against the full Protein Data Bank (pdb100) returned bacterial RT-Eco1 as the top hit for all six enzymes (*E* = 6.9 × 10^*−*18^ to 1.3 × 10^*−*10^, bit scores 326–534) [17, 42, 46]. This hit outscored group II intron RT 6AR1 by 39–232 bits for the five RT1 models and tied in bit score for dual-RT RT2 (326 bits; *E* = 1.3 × 10^*−*10^ vs. 8.7 × 10^*−*10^). Minimal compact RT1 (269 aa) aligned across residues 6–268 (97.8% of its length), whereas the five enzymes with N-terminal extensions aligned across their C-terminal RT and thumb/CTD regions (residues 162–493 of SA1 RT1, 130–423 of nvRNAP RT1, 65–362 of divergent RT1, 224–563 of dual-RT RT1, and 202–559 of dual-RT RT2), leaving their N-terminal extensions unaligned. Querying the folded N-terminal domain of SA1 RT1 alone (residues 1–209) against pdb100 yielded no close match among experimental structures in the PDB.

### Relationship of RT1 and RT2 to bacterial and viral retron enzymes

In the unrooted tree of 1,089 RTs, all 69 ART representatives grouped with 367 bacterial retron RTs (UFBoot = 87%, SH-aLRT = 90.8%). By contrast, all 104 UG27 RTs group with non-retron RTs, indicating that UG27 RTs are phylogenetically distinct from the ART-RTs (**Fig. 5**). Most ART representatives (63 of 69, including the 608-aa HG1-linked divergent RT1 on k141_663526) formed a single well-supported main clade (UFBoot = 100%) in which RT1 enzymes were the closest relatives of RT2. The remaining six representatives clustered within the environmental viral retron-RT clade (**Fig. 5**); these untyped 370–395-aa divergent RT1 proteins entered the census via weak cross-hits to the full-length RT1 profile (181.8–190.4 bits) while scoring much higher on an environmental viral retron-RT profile (372.8–510.8 bits; Supplementary Data S1). The 1,089-tip tree grouped the main ART clade with that environmental viral clade (UFBoot = 97%). The environmental viral plus untyped divergent-RT1 clade sat closer to the 79 bacterial reference retrons (UFBoot = 44–94%), while the main ART clade remained distinct outside bacterial retrons (**Fig. S3**). Which bacterial retron types are closest to ARTs and whether RT2 diverged before or during RT1 diversification remain unresolved.

**Figure 5:**
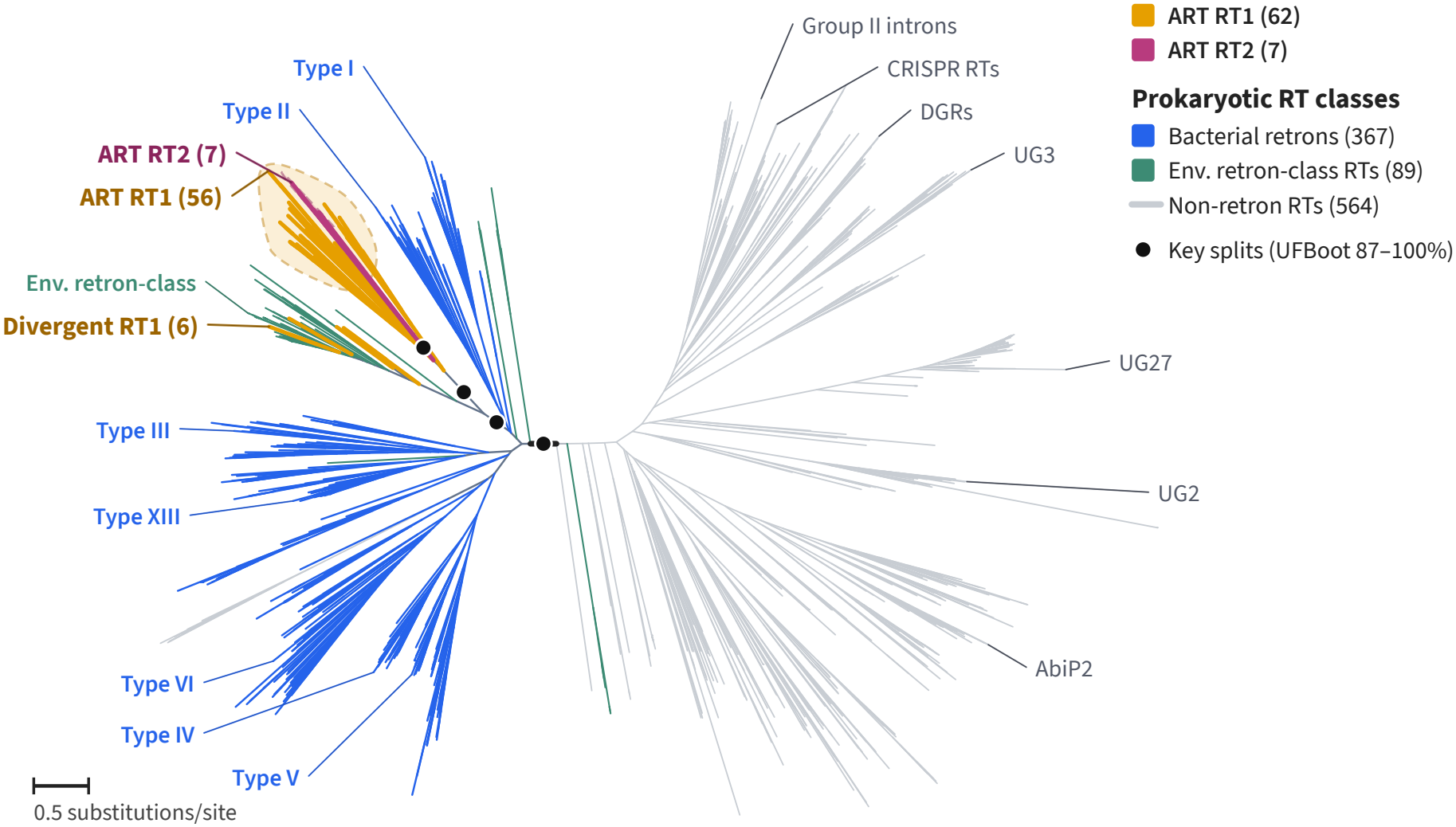
Phage ART enzymes group with viral retron-class RTs. Unrooted maximum-likelihood phylogeny of 1,089 prokaryotic RTs. Outer labels mark the largest contiguous tip runs of major bacterial retron types and non-retron RT classes. The shaded dashed contour encloses the 63-tip main ART clade (56 RT1, including the HG1-linked divergent RT1 k141_663526, and all 7 RT2), whereas the other six divergent RT1 representatives cluster with environmental viral retron-class RTs. Black dots mark four splits (ordered from the central calibration branch toward ART RT2).

The tree of all 263 [YF]xDD-retaining ART enzymes also separated RT1 from RT2 (**Fig. S2A**). Most RT1 proteins retain the retron motifs in Regions X and Y, both of which are absent from RT2 and UG27 (**Fig. 4B**). RT2 grouped with RT1 in the phylogeny, suggesting a relationship to retrons, although its scores on the general retron profile HMM overlapped those of non-retron enzymes. Together with the arrays of candidate *msr/msd* RNAs, retron-type RT1 structures, and modular partner genes, these phylogenies place phage RT1 and RT2 among viral retron-related elements distinct from both typed bacterial retrons and UG27.

## Discussion

The RNA arrays and their adjacent reverse transcriptases provide converging bioinformatic evidence linking phage ARTs to retrons. The repeats in these loci were initially compared to CRISPR elements [1]. In our analysis, they correspond to conserved stem-loops and closing stems within predicted noncoding RNAs (**Fig. 1B–D**; **Fig. 3B**). Representative repeat units are predicted to fold into candidate *msr/msd* structures in which complementary a2/a1 arms enclose an unpaired guanosine at the canonical retron priming position (two to three of five repeats in SA1), two conserved *msr* stem-loops, and a variable hairpin in the position of the retron DNA template (**Fig. 1D,E**; **Fig. 3B**). Most RT1 enzymes (90–91%) also retain the retron Region X and Y sequence motifs, and predicted structures across RT1 clades conserve a retron-type thumb domain (**Fig. 4A–C**). In prokaryotic RT phylogenies, ART enzymes group with viral and bacterial retron-class RTs outside typed bacterial retron clades, and they separate from the prophage UG27 enzymes that copy tandem RNA repeats into short, single-stranded hairpin DNAs (**Fig. 5**; **Fig. S3**) [2, 7, 13]. These features suggest that phage ARTs form a viral retron-related family, although their exact branching relationship to bacterial retrons remains unresolved.

Unlike bacterial retrons, a shared *msr/msd* recognition scaffold could allow one RT1 enzyme to copy several distinct templates from the same locus. How sequence variation among repeats and paired guanosines at the priming junction, as in LPJP1 (**Fig. 3B**), influence which units are copied remains unresolved. Transcription across the SA1 locus during infection is consistent with excess template production upstream of a co-transcribed two-gene enzyme operon (**Fig. 2**), an arrangement shared with some bacterial retron toxin–antitoxin systems [9]. Two experiments would identify which repeats are copied and test whether RT1 synthesizes the RNA-linked msDNA characteristic of retrons: sequencing single-stranded DNA produced with active versus catalytically inactive RT1 or priming-guanosine mutants, and assaying 2^*′*^–5^*′*^ debranching sensitivity on denaturing gels [4, 14].

Unlike RT1, RT2 lacks retron Regions X and Y and carries [FVI]LG in motif 7 (**Fig. 4B**). In every intact dual-RT locus, RT2 lies immediately downstream of a conserved ∼ 340-nt intergenic sequence that lacks an enclosing a2/a1 stem (**Fig. 3A**; **Fig. S1**). Two RTs cooperate in the bacterial antiphage system DRT3, where Drt3a copies an RNA template into one DNA strand and Drt3b specifies the complementary strand through protein-templated synthesis [62, 63]. Whether phage RT1 and RT2 likewise contribute to a shared DNA product remains open. However, RT2 also occurs without RT1, accompanied by distinct upstream noncoding elements (**Fig. 3A**), suggesting either that RT2 can act independently of RT1 or that these single-RT2 loci are reduced derivatives of dual-RT cassettes.

As in bacterial retrons, related phage RTs occur with diverse partner gene families (**Fig. 3A**) [7, 13]. Among the six unannotated homologous groups (HG1–HG6), only the most widespread partner, HG1, aligned to GNAT-family N-acetyltransferases. In dual-RT loci, RT1 and RT2 each adjoin a deeply diverged HG1 paralog (HG1a and HG1b), and five dual-RT phages carry a divergent RT1–HG1a module alongside RT2–HG1b sequences whose divergence is typical of the core group (**Fig. 3C**; **Fig. S2**). Such exchanges indicate that an ART enzyme and its adjacent partner can move together as a unit.

Phages and their satellites encode conflict systems that exclude competing viruses or counter bacterial immunity [64–66]. Phage ARTs may play similar roles during infection [8, 9, 12]. Although our survey focuses on uncultivated metagenomic assemblies, two reside in cultured jumbo phages with laboratory hosts: RT1–HG5 across 11 staphylococcal phages, including SA1, and tandem RT1–HG1 cassettes in *Listeria* phage LPJP1 (**Fig. 1A**; **Fig. 3A**; **Table S1**). Because SA1 expresses both its RNA array and the co-transcribed RT1–HG5 module within minutes of infection (**Fig. 2**), these cultured phages provide tractable systems for testing phage ART functions in counter-defense and superinfection exclusion. Beyond their natural roles in phage–host conflict, phage ARTs that process tandem RNA arrays could serve as compact platforms for multiplexed intracellular DNA synthesis and gene editing.

## Data and code availability

Supplementary Data S1 lists accessions, contig coordinates, and other information for all 226 ART-RT records; **Table S1** summarizes locus arrangements. Annotated sequences of the 197 non-redundant locus windows (FASTA, GenBank, GFF3, and protein FASTA) are provided in Supplementary Data S2. The motif-and-stem ncRNA scanner and interactive locus viewer are available at github.com/mgtools/retron2 and omics.informatics.indiana.edu/myRT/ART.php.

## Acknowledgments

We thank members of the Finkelstein lab for constructive feedback and Claus Wilke for computational resources. This work was supported by Welch Foundation grant F-1808 (to I.J.F.).

## Author contributions

I.J.F. and Y.Y. conceived the study. Y.Y. identified the candidate retron RNA repeats in the initial seed genomes and developed the motif-and-stem ncRNA scanner and interactive locus viewer. I.J.F. performed the metagenomic census, covariance-model, transcriptomic, structural, and phylogenetic analyses, prepared the figures and reproducible pipelines, and wrote the manuscript with input and revisions from Y.Y.

## Use of generative AI

Gemini 4 Neon (Google) and Claude Opus 5 (Anthropic) were used to assist with writing analysis and figure-generation scripts and editing manuscript text. The authors take full responsibility for the content of the manuscript.

