## Supplementary Information for "Retron-like reverse transcriptases in bacteriophages occur with tandem RNA arrays and diverse partner genes"

[1] *Department of Molecular Biosciences, University of Texas at Austin, Austin, TX, 78712, USA*
[2] *Center for Systems and Synthetic Biology, University of Texas at Austin, Austin, TX, 78712, USA*
[3] *Computer Science Department, Luddy School of Informatics, Computing, and Engineering, Indiana University, Bloomington, IN, USA*
[*] *Correspondence: ilya@finkelsteinlab.org, yye@iu.edu*


### Supplementary data files

Supplementary Data S1 (`Data_S1_ART_RT_Loci_Accessions_and_Annotations.tsv`) contains one row per ART-RT record (226 rows) and complements Figures S1–S3 and Table S1. For each record, it provides the public accession, source database, retrieval URL, contig coordinates, gene arrangement, RT motif calls, NR95 cluster, flanking families, ncRNA counts, and window redundancy group (197 non-redundant windows).

Supplementary Data S2 (`Data_S2_ART_RT_Nonredundant_Operons.tar.gz`) provides the annotated RT-sense $\pm 12$-kb locus windows for all 197 non-redundant loci under the same `ART_`*nnn* identifiers as Supplementary Data S1. Each window is given as nucleotide FASTA, GenBank, GFF3, and protein FASTA with ORF, Pfam-A, and ncRNA annotations, along with an index mapping all 226 records to their representative windows.

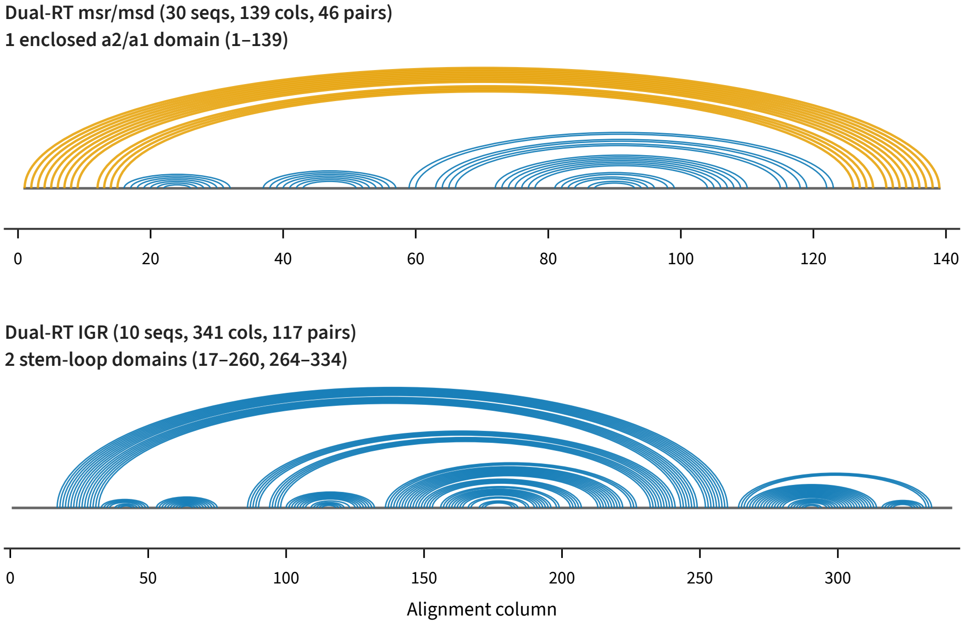


**Figure S1: Dual-RT noncoding RNA consensus structures.** Consensus base-pair arcs for the upstream Dual-RT *msr/msd* repeat (top; orange arcs show the enclosing a2/a1 stem) and the HG1a–RT2 intergenic element (bottom; two stem-loop domains without an enclosing a2/a1 stem).

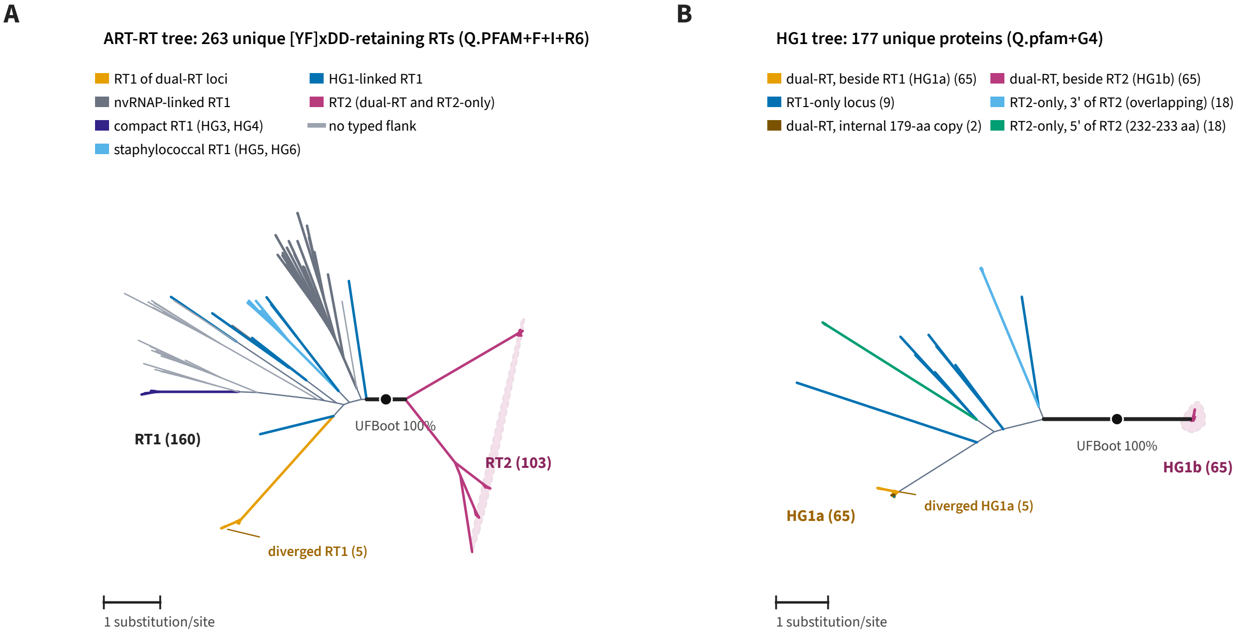


**Figure S2: Maximum-likelihood phylogenies of [YF]xDD-retaining ART-RT and HG1 proteins.** Unrooted trees of **(A)** all 263 unique [YF]xDD-retaining ART-RT proteins (257 full-length and six contig-edge-partial or N-terminally frameshifted/truncated ORFs; colored by locus arrangement) and **(B)** 177 unique HG1 proteins (colored by locus position), drawn as in **Fig. 5**. Black dots on the central branches mark the splits (UFBoot = 100%) separating RT1 ($n = 160$) from RT2 ($n = 103$, shaded dashed contour) and dual-RT HG1b ($n = 65$, shaded dashed contour) from HG1a and single-RT1 HG1 copies; the two HG1 paralogs of RT2-only loci form two separate clades outside HG1b. Callouts label the five-phage dual-RT sublineage with co-diverged RT1 and HG1a (**Fig. 3C**, inset).

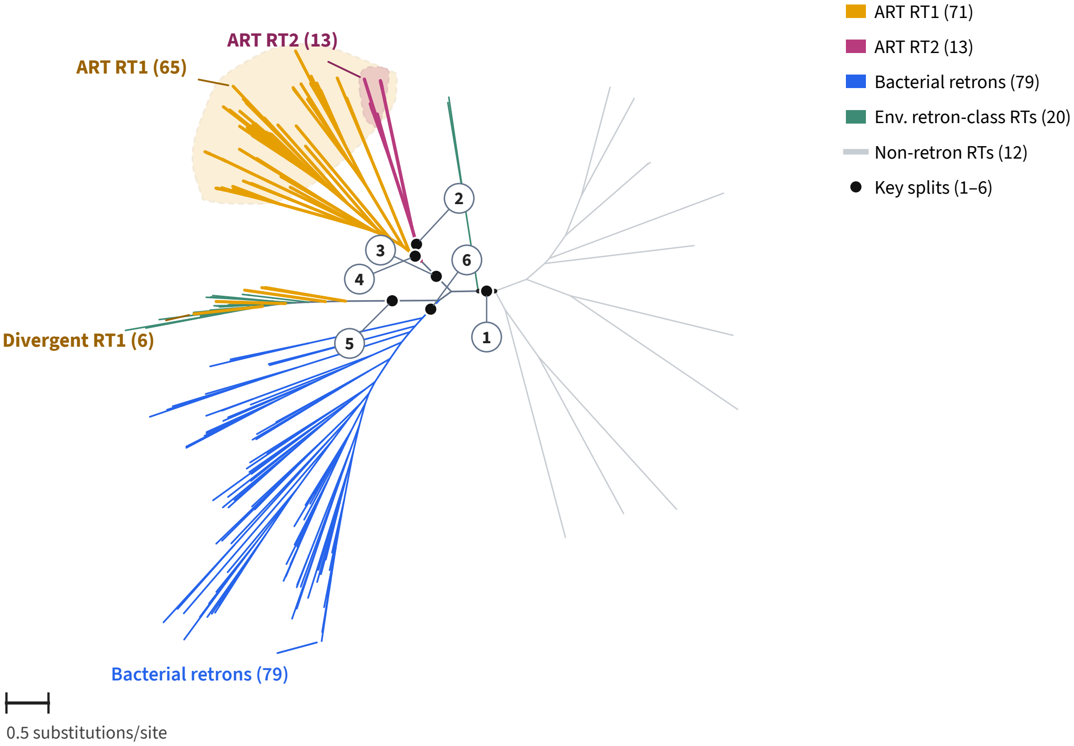


**Figure S3: Focused 195-tip retron and ART-RT phylogeny.** Unrooted maximum-likelihood tree of 84 ART representatives (95% identity; 71 RT1, 13 RT2), 79 bacterial reference retrons, 20 environmental viral retron-class RTs, and 12 non-retron outgroups inferred under the best-fit model (Q.PFAM+F+I+R8, 494 columns) and drawn as in **Fig. 5** (shaded dashed contours enclose the main ART clade and RT2). Black dots and circled numbers mark six splits, with UFBoot support shown here (sensitivity controls in parentheses): (1) outgroup calibration split, 96% (98%, 96%, 100% including two environmental viral RTs, 93%); (2) RT2 clade, 100% (100%, 100%, n.a., 100%); (3) main RT1 + RT2 clade, 100% (100%, 100%, n.a., 98%); (4) main RT1 excluding RT2, 71% (87%, absent, 100%, absent); (5) six of the seven divergent RT1 representatives with environmental viral RTs, 100% (100% in all four controls); and (6) all 79 bacterial reference retrons excluding ART and environmental viral RTs, 98% (97%, 99%, 99%, 68%).

**Table S1: Gene arrangements across 226 bacteriophage and metagenomic ART-RT records.**

| Arrangement | $5'$-to-$3'$ gene order (RT sense) | Records / NR win. | Primary-RT NR95/85 | Associated ncRNA model(s) (hit records) | Primary sources |
| --- | --- | ---: | ---: | --- | --- |
| Staphylococcal phages | HG6 – [ncRNA × 4–5] – RT1 – HG5 | 12 / 11 | 7 / 4 | SA1/MarsHill/LY01/S6/Pooled (12/12) | GenBank / INPHARED, Logan |
| HG1-linked RT1 | [ncRNA] – RT1 – HG1 | 11 / 7 | 7 / 6 | LPJP1, L0050-like repeat (5/11) | VIRE, IMG/VR, HPGC, SPIRE, GenBank, Logan |
| Dual-RT (RT1 + RT2) | HG2 – [ncRNA × 2–5] – RT1 – HG1a – [Dual-RT IGR] – RT2 – HG1b | 67 / 66 | 5 / 2 | Dual-RT *msr/msd*, Dual-RT IGR (67/67) | VIRE, Logan |
| RT2-only | HG1 – [Dual-RT / RT2-only IGR] – RT2 – HG1 – HG2 | 39 / 39 | 9 / 4 | Dual-RT IGR, RT2-only IGR (24/39) | VIRE, Logan |
| Compact RT1 | HG3 – [compact-RT1 ncRNA] – RT1 (269 aa) – HG4 | 28 / 26 | 6 / 3 | Compact-RT1 ncRNA (28/28) | VIRE, Logan, IMG/VR |
| nvRNAP-linked RT1 | RT1 – nvRNAP | 46 / 27 | 21 / 21 | none detected (0/46) | IMG/VR, Logan, VIRE, HPGC, SPIRE |
| Single RT1 (untyped flank) | RT1 | 23 / 21 | 21 / 18 | none detected (0/23) | VIRE, IMG/VR, Logan, ENA |
| **Total** | **All co-oriented on sense strand; 0 single-ORF RT–partner fusions** | **226 / 197** | **76 / 58*** | **554 hits (136/226 records)** | **213 byte-unique windows** |

*All-RT NR95/NR85 totals across all 264 unique RT proteins (81 NR95 / 61 NR85) combine three sets: the 76 / 58 primary-RT clusters listed above; 4 NR95 / 2 NR85 clusters of secondary RT2 proteins from dual-RT loci (including the 211-aa $3'$-truncated fragment lacking [YF]xDD); and 1 NR95 / 1 NR85 cluster for the second tandem RT1 of *Listeria* phage LPJP1. Five unique RT proteins are shared identically between the compiled viral databases and Logan SRA. Six contig-edge-partial or N-terminally frameshifted/truncated [YF]xDD-retaining ORFs form NR95 singletons: four fall below the 80% length-ratio clustering rule, and two pass it but fall below 95% global alignment identity because of terminal truncation.
