## Supplementary Data S2 for "Retron-like reverse transcriptases in bacteriophages occur with tandem RNA arrays and diverse partner genes": README.md

# Supplementary Data S2: non-redundant ART-RT operons

197 annotated locus windows, one per non-redundant window of the 226 ART-RT database records of
Supplementary Data S1. Each window is the RT-sense region from 12 kb upstream of the first RT ORF to 12 kb
downstream of the last one (shorter where a contig ends), as scanned for ORFs, Pfam domains and covariance-model
hits in the survey of Fig. 3.

| gene arrangement | records (Data S1) | operons here |
|---|---|---|
| Dual-RT (RT1 + RT2) | 67 | 66 |
| nvRNAP-linked RT1 | 46 | 27 |
| RT2-only | 39 | 39 |
| Compact RT1 (HG3 + RT1 + HG4) | 28 | 26 |
| Single RT1 (no typed flanking family) | 23 | 21 |
| Staphylococcal phages (HG6 + RT1 + HG5) | 12 | 11 |
| HG1-linked RT1 | 11 | 7 |
| total | 226 | 197 |

## Files

| file | content |
|---|---|
| `operons_nr197.tsv` | One row per operon: accession, source database, retrieval URL, arrangement, window coordinates on the source contig, RT calls, covariance-model hits, the records it represents, and whether it is drawn in Fig. 3 (`fig3_panels`). |
| `redundancy_map_226.tsv` | All 226 records of Data S1 with their redundancy group and representative operon. |
| `operons_nr197.fna` | Window sequences (197 records, headers `ART_nnn`). |
| `genbank/ART_nnn.gbk` | One annotated GenBank record per operon: 4773 ORFs and 521 covariance-model hits in total. |
| `operons_nr197.gff3` | The same features as GFF3, with positions relative to the first RT start (`rel_to_first_rt_start`). |
| `operons_nr197.proteins.faa` | Protein of every ORF overlapping a window (4772 sequences; headers are the GenBank `locus_tag`). |
| `fig3/fig3A_representative_tracks.tsv` | Genes and RNA elements drawn for the seven loci of Fig. 3A. |
| `fig3/fig3B_repeat_monomers.tsv`, `.dbn` | The three repeat monomers of Fig. 3B with window coordinates and predicted structures. |
| `SHA256SUMS` | SHA-256 of every file in this archive. |

## Conventions

- Operon identifiers are the `locus_id` values of Data S1 (`ART_001`-`ART_226`).
- Redundancy groups are those of Data S1 (`window_redundancy_group`: byte-identical windows, or windows at
  >= 99.95% gapped sequence containment or circular rotation; 14 multi-record groups). The representative of
  a group is its longest archived window; ties go to a record with the full source contig, then to the lowest
  identifier. Annotations are those of the representative record.
- Coordinates are 1-based and inclusive. Windows are oriented so that the RTs read on the plus strand;
  `window_source_start`, `window_source_end` and `window_source_strand` place a window on its source contig
  (an end beyond the contig length marks a window that wraps the origin of a circular contig).
- ORFs are the calls carried by the discovery pipeline (`discovery_catalog`) or pyrodigal-gv 0.3.2 calls on the
  Logan SRA contigs and L0050 (`pyrodigal-gv`), translated with Genetic Code 11 (Genetic Code 4 for `ART_034`).
  291 ORFs extend beyond a window; they are drawn to the window edge as partial features. Their full-length
  protein is in the protein FASTA, except where the source sequence ends inside the ORF (1 ORF).
- `RT1` and `RT2` follow the RT subclass of Data S1. `HG1`-`HG6` and `nvRNAP` are the flanking-family profile
  calls used for the gene arrangements. Pfam-A 38.2 domains (gathering cutoffs) are listed for every ORF with a hit.
- The retrieval URL and protein SHA-256 of each record are in `operons_nr197.tsv` and `operons_nr197.gff3`.
- `ncRNA` features are the non-overlapping Infernal 1.1.5 hits of the custom covariance models at E <= 1e-3
  (model names as in Table S3 and Data S1); `fig3A_feature` gives the class used to color them in Fig. 3A.
